# [FeFe]-hydrogenases prime oxidative stress tolerance in the anaerobic pathogen *Clostridium perfringens*

**DOI:** 10.64898/2026.12.21.775908

**Authors:** Jessica Solari, Caitlin Welsh, Marion Jespersen, Henrik Land, Warunika Karunasiri, Lisa Barbieri, James P. Lingford, Astrid K.M. Stubbusch, Joel R. Steele, Ralf B. Schittenhelm, Francesca Valetti, Dena Lyras, Samuel C. Forster, Gustav Berggren, Chris Greening, Thomas D. Watts

## Abstract

Hydrogenases enable diverse microorganisms to consume or produce H_2_ to meet their energy needs. Most species within the anaerobic bacterial genus *Clostridium* encode multiple [FeFe]-hydrogenases. Yet to date, the only described physiological role of these enzymes is to produce H_2_ as a fermentative end-product, and it remains unexplained why they require multiple apparently similar enzymes. Here, we investigated the function of the four seemingly redundant [FeFe]-hydrogenases encoded by *Clostridium perfringens,* an aerotolerant facultative pathogen found in humans, animals and the environment, and the fastest growing fermentative organism. We show that all four [FeFe]-hydrogenases are widespread and highly conserved across 573 *C. perfringens* genomes, indicating that they are part of the core genome. They comprise a canonical group A1 hydrogenase implicated in fermentative H_2_ production, an unconventional [FeFe]-hydrogenase-rubrerythrin fusion protein, and two group B hydrogenases of unknown function, each of which was active when recombinantly expressed. Transcriptomics and shotgun proteomics of a representative *C. perfringens* gut commensal isolate showed differential expression and production of each hydrogenase across growth stages and stress conditions. Biochemical characterisation showed Hyd1 as the predominant active hydrogenase during fermentative growth, consistent with its role in H_2_ production, and demonstrated its ability to retain activity following oxygen exposure. Targeted deletion of the gene encoding the [FeFe]-hydrogenase-rubrerythrin chimera significantly increased sensitivity of *C. perfringens* to hydrogen peroxide. Competitive co-culture assays with wild-type, mutant and complemented derivatives, confirmed that both the hydrogenase and rubrerythrin domains were important for oxidative stress resistance, suggesting that the enzyme likely utilizes H_2_-derived electrons to drive the reduction of reactive oxygen species. Collectively, our results reveal that [FeFe]-hydrogenases are functionally divergent rather than redundant, and highlight a previously unrecognised link between hydrogen metabolism, oxygen-tolerance and oxidative stress resistance in bacteria within the gut.

## Introduction

*Clostridium* are a genetically and metabolically diverse group of obligately anaerobic, spore-forming bacteria that occupy a range of environments, including the gastrointestinal tract of humans and animals (1–3). While the metabolic capacity of *Clostridium spp*. is broad, they primarily derive energy through the fermentation of carbohydrates and amino acids, producing short-chain fatty acids such as butyrate and acetate together with molecular hydrogen (H_2_) as major end products (4). H_2_ production plays a fundamental role in anaerobic metabolism by regenerating reduced electron carriers including ferredoxin and NADH, thus maintaining intracellular redox balance by disposing excess reductant (5, 6). H_2_ production is catalysed by hydrogenases, which are a diverse family of metalloenzymes that reversibly reduce protons to H_2_ (7–9). Hydrogenases are classified according to the metal composition of their catalytic centre into [NiFe], [FeFe] and [Fe] hydrogenases, with further subdivision based on phylogeny and function, including H_2_ evolution, H_2_ uptake, and electron bifurcation (7, 8). While the distribution and diversity of hydrogenases have been extensively explored through comparative genomics, the physiological functions of many hydrogenase subgroups remain poorly understood.

*Clostridium* are known for their capacity to produce large quantities of H_2_ and typically encode multiple [FeFe]-hydrogenases, and more rarely [NiFe]-hydrogenases, resulting in complex and highly modular hydrogenase repertoires (10). Many clostridial species possess several [FeFe]-hydrogenases, each seemingly capable of H_2_ production based on sequence homology, yet the evolutionary and physiological rationale for maintaining these multiple hydrogenase enzymes remains unclear (6, 10). Furthermore, clostridial [FeFe]-hydrogenases frequently possess unusual and modular domain architectures, including additional iron-sulfur (FeS) clusters and accessory redox domains that are absent from canonical bacterial hydrogenases, suggesting specialised functions extending beyond fermentative H_2_ production (6, 10–12). Although these modular enzymes have been readily identified through genome sequencing, the vast majority remain experimentally uncharacterised. Emerging evidence indicates that some clostridial hydrogenases have evolved functions beyond energy metabolism: a hydrogenase was recently described that couples H_2_ oxidation to peroxide reduction *in vitro*, suggesting a role in oxidative stress tolerance (11). [FeFe]-hydrogenases are typically highly sensitive to oxygen exposure, which results in irreversible inactivation, although there is evidence that some of these hydrogenases are surprisingly oxygen tolerant. Most notably, the CbA5H hydrogenase from *Clostridium beijerinckii* adopts an oxygen-protected H_inact_-state mediated by a molecular safety cap that shields the catalytic H-cluster from degradation, potentially allowing this bacterium to rapidly resume fermentative H_2_ production even after oxygen exposure (13, 14). Clostridial hydrogenases have also been implicated in host infection, where the hydrogenases of *Clostridium perfringens* were upregulated in a model of avian necrotic enteritis infection (15), and hydrogenases are represented in the spore proteome of *Clostridioides difficile* (16).

To investigate the functional diversity of clostridial hydrogenases, we focused on *C. perfringens. C.perfringens* is a ubiquitous gastrointestinal commensal and an important pathogen of humans and animals that causes severe toxin-mediated wound, gastrointestinal and foodborne infections (1, 17, 18). As the fastest growing fermentative organism, capable of doubling times of 6-10 minutes in optimal conditions (19), *C. perfringens* rapidly produces high levels of H_2_ during growth. Despite being an obligate anaerobe, it is also surprisingly aerotolerant, capable of resuming growth after prolonged oxygen exposure. One reason for its fast growth may be its arsenal of four [FeFe]-hydrogenases that differ in phylogeny and domain architecture (6, 10, 11, 18, 20, 21). This includes two group A [FeFe]-hydrogenases, specifically a canonical enzyme likely coupled to the regeneration of reduced ferredoxin during fermentation (*hyd1*) (5), and a hydrogenase-rubrerythrin chimera (*hyd2;* also called CperHydR) (11). *C. perfringens* also encodes two group B [FeFe]-hydrogenases (*hyd3* and *hyd4*), a recently characterised lineage of enzymes that predominate H_2_ production in the human gut (21, 22). Most [FeFe]-hydrogenases are O_2_ labile and can be permanently inactivated by oxygen, though some group B [FeFe]-hydrogenases display O_2_ stability and can recover from oxygen exposure (23). It is unclear whether *C. perfringens* hydrogenases are oxygen-tolerant and, if so, whether they contribute to the remarkable aerotolerance of *C. perfringens* (18). Why this organism requires multiple hydrogenases with apparently overlapping catalytic activities, and how these enzymes integrate into central metabolism and stress adaptation, remains largely unclear. Previous work showed deletion of the canonical group A [FeFe]-hydrogenase in *C. perfringens* strain 13 severely impacted H_2_ production and growth (5), illustrating its central role in metabolism. Deletion of *feoB*, which encodes the major ferrous iron importer in *C. perfringens*, also resulted in loss of gas production, supporting the role of [FeFe]-hydrogenases as the major enzymes responsible for gas production (24). By contrast, the hydrogenase domain of the group A1 [FeFe]-hydrogenase-rubrerythrin fusion protein shows 60% amino acid sequence identity with the *Clostridium pasteurianum* hydrogenase CpII, which is catalytically biased towards H_2_ oxidation (6, 25). A recent study showed that purified [FeFe]-hydrogenase-rubrerythrin enzyme reduces peroxide *in vitro* (11), although its contribution to *C. perfringens* physiology remains unknown. To address these open questions, we used a combined approach comprising genomics, transcriptomics, proteomics, native and recombinant hydrogenase purification, activity profiling, and mutagenesis to investigate the functional redundancy and oxygen tolerance of the four hydrogenases from *C. perfringens*.

## Methods

### Bacteria, media, and growth conditions

All strains used in this study were derivatives of the human commensal gut-associated *C. perfringens* isolate CC01445 from the Australian Microbiome Culture Collection (AusMiCC) (https://ausmicc.org.au) (All bacteria used in this study are listed in **Table S1**). All *C. perfringens* strains were grown in Brain Heart Infusion (BHI) broth (Difco) or on BHI agar supplemented with 0.375% (v/v) glucose. BHI broth was supplemented with 8.25 nM cysteine free base, 4.4 µM Resazurin 7.67 µM Hemin and 0.1% w/v sodium thioglycolate (BHIS) for native hydrogenase purification. *E. coli* strains were propagated in Luria-Bertani (LB) broth, supplemented with 1.5% agar where required. Where indicated, broths and agar were supplemented with antibiotics with following concentrations: thiamphenicol 10 μg/mL, erythromycin 50 μg/mL, anhydrous tetracycline 500 ng/mL. *C. perfringens* growth experiments were conducted as follows, glycerol stock of *C. perfringens* stored at −80°C was plated onto BHI agar and incubated overnight at 37°C in a Don Whitley Anaerobic Cabinet (Don Whitley Workstations) or Coy Anaerobic chamber with an atmosphere of N_2_:H_2_ 97:3. Overnight cultures were prepared with 3 mL of pre-reduced BHI broth aliquots inoculated with isolated colonies and incubated overnight anaerobically at 37 °C. Overnight cultures were used to inoculate 30 mL of pre-reduced media in 120 mL serum vials sealed with lab-grade butyl rubber stoppers to a starting concentration of OD_600_ 0.025. To normalise the starting gas concentration, all cultures were flushed with 100% N_2_ for 5 minutes before being incubated at 37 °C. For growth curves, 1 mL aliquots were removed from each vial hourly with a sterile gastight syringe and OD_600_ was read using an Eppendorf BioSpectrometer. Growth rates were determined using the slope of the linear exponential phase and max growth yield was determined using an average of the OD_600_ readings taken at late stationary phase subtracted from the starting OD_600_ for each replicate.

For hydrogenase activity gel assays, cultures were prepared as above, but in 100 mL of BHIS in DURAN bottles. Immediately after inoculation, the headspace of each bottle was flushed with N_2_ for 10 min, and cultures were incubated anaerobically at 37 °C. Growth was monitored spectrophotometrically by measuring OD_600_ and cultures were harvested anaerobically at ∼3, 4, 7, 9, 48 and 120 hours post-inoculation. At each time point, between 10-20 mL of culture was removed from each bottle, and samples from the four replicate cultures were pooled (total volume of 40-80 ml). Cells were harvested anaerobically by centrifugation at 6,000 × *g* for 30 min at 4 °C. The supernatant was discarded, and the cell pellets were transferred to 100 mL DURAN bottles, sealed with black butyl rubber stoppers (Rubber BV) and GL 45 open-top screw caps (Corning® high-temp PBT) under a slight positive pressure of N_2_, flash-frozen in liquid nitrogen and stored at −80 °C, until further usage.

For native purification, cultures were grown in 500 mL DURAN bottles sealed with gray bromobutyl Duran rubber stoppers (DWK Life Sciences) and GL 45 open-top screw caps (Corning® high-temp PBT). Each bottle contained 250 mL of BHIS broth supplemented with freshly prepared 0.1% (w/v) sodium thioglycolate. Immediately after inoculation, the headspace of each bottle was flushed for 10 min N_2_, and the cultures were incubated statically at 37 °C until OD_600_ ∼1.7. The cells were harvested by centrifugation (6000 x *g*, 30 min, 4 °C). The supernatant was discarded, and the cells were washed with 50 mM Tris-HCl, 150 mM NaCl, pH 8.0, under the same centrifugation conditions. The supernatant was discarded and the cells were flash-frozen in liquid N_2_ and stored at -80 °C until further use. A total of 40 g (wet weight) of cells was harvested for the native purification.

### Gas chromatography

Triplicate wildtype and Δ*hyd2 C. perfringens* cultures were prepared as described above. After an initial sample take upon inoculation, 2 mL gas samples were taken every two hours from the vial headspace with a gas-tight syringe and injected into 3 mL gas-tight exetainers that had previously been flushed with N_2_. H_2_ concentration was measured using a gas chromatograph containing a pulse discharge helium ionisation detector (model TGA-6791-W-4U-2, Valco Instruments Company Inc). Standards of known H_2_ concentrations (0.1%, 1%, 7%, 10%, 15%) were also measured to generate a calibration curve.

### Genomics analysis

*C. perfringens* genomes were sourced from previous studies (21, 26–28), and the Australian Microbiome Culture Collection (AusMiCC:https://ausmicc.org.au/) (**Table S2**). Genome quality was assessed using CheckM2 (v1.1.0, default uniref100.KO.1.dmnd database) (29) with a threshold of >95% completeness and <5% contamination, any genomes that did not meet these criteria were removed from analysis (**Table S3**). A total of 573 selected genomes were screened for homologues of the two group A1 and two group B [FeFe]-hydrogenases using DIAMOND (v2.2.5) (30) with an amino acid identity threshold of >60% and alignment coverage of ≥80% (**Table S4**). GTDB-Tk (v2.8.0) (31) de_novo_wf workflow was used to infer an approximately maximum-likelihood phylogenetic tree (using the bac120 marker set and GTDB release 232, FastTree WAG model, SH-like local support values). GTDB reference genomes were excluded from the tree (--skip_gtdb_refs), ensuring the tree only contained the 573 *C. perfringens* genomes plus a representative *Clostridium baratii* genome (CC01452) as an outgroup, which was used to root the tree (later pruned from the tree). The tree was visualised and annotated using iTOL (v7) (32). The presence and absence of each hydrogenase was used to decorate the outside of the phylogenetic tree to understand hydrogenase prevalence and conservation along with metadata for each genome including its source, site and location.

### AlphaFold3 structural prediction and cofactor modelling

The AlphaFold3 (AF3) webserver was used to predict the structures of [FeFe]-hydrogenases Hyd1 to Hyd4 (33). We inferred cofactor composition and stoichiometry for each of the hydrogenases by comparing the structural similarity of their *apo* AF3 models with experimentally determined [FeFe]-hydrogenases and ferredoxins found in the Protein Databank using Foldseek (release 10-941cd33) (34). From there, we provided chemical component dictionary (CCD) codes as input into AF3 in order to predict the *holo* structures of Hyd1 to Hyd4. Interestingly, AF3 could not accurately predict the Fe^3+^-bound forms of Hyd2’s two rubredoxin domains when provided the full length sequence and all CCD codes, but did accurately predict the holo rubredoxin structures when provided only the sequence of the domain plus the Fe^3+^ CCD code. Therefore, we made a composite model of Hyd2 that combined (1) a full length model of Hyd2 with the H-cluster and [4Fe-4S] clusters bound, and (2) two smaller models of the rubredoxin domains alone, each binding Fe^3+^. The composite model was constructed in UCSF ChimeraX (v1.12) (35) by structurally superposing the models using the ‘matchmaker’ command, followed by combining them into one model with the ‘combine’ command. AF3 models, confidence scores, and data files are provided in (**Figure S1**). Multiple sequence alignment was performed using ClustalO (v1.2.4)(36).

### Mutagenesis and complementation

Deletion of the gene encoding the group A [FeFe]-hydrogenase-rubrerythrin chimera was performed using allelic exchange mutagenesis as outlined previously (37). Briefly, an allelic exchange plasmid was constructed by Genscript (Singapore) with the 2054 bp upstream and 2000 bp downstream sequences flanking *hyd2* cloned either side of an *ermQ* resistance cassette in the mobilisable *C. perfringens* suicide plasmid pJIR2715 (38), to produce the resultant plasmid pTW34 (all plasmids used in this study are listed in **Table S5)**. pTW34 was used to transform HB101(pVS520) to chloramphenicol resistance, before subsequent mobilisation into CC01445 as previously described (21, 26). Δ*hyd2* mutants were selected by plating transconjugants onto BHI agar supplemented with erythromycin, and confirmed by junction PCR using primers pairs TWP25/TWP148 and TWP24/149 (**Table S6**). Mutant genomic DNA was extracted as previously described (39) and confirmed via whole genome sequencing (Illumina short-reads 150 bp paired-end, BMKgene, Beijing) assembled with unicycler (v0.5.1) (40). Mutant genomes were screened for secondary mutations using snippy (v4.6.0) (https://github.com/tseemann/snippy). To complement the Δ*hyd2* mutation, a 2766-bp fragment encompassing the *hyd2* promoter and coding region was amplified from CC01445 genomic DNA using primer pair TWP171/TWP172 (**Table S7),** and cloned into *Kpn*I/*Sal*I sites of pJIR750 (41). Putative clones were confirmed by PCR and total plasmid sequencing (Oxford-Nanopore sequencing, Monash Genomics and Bioinformatics Platform - Genomics Node), and the final vector was denoted pTW35. Domain architecture of *hyd2* was determined using InterProScan (42). pTW35 truncation derivatives lacking either the [FeFe]-hydrogenase (pTW36) or rubrerythrin (pTW37) domains were synthesised by Genscript (Beijing). Complementation vectors, pTW35, pTW36 and pTW37 were introduced into CC01445 *via* electroporation as previously described (43).

### Transcriptomics

*C. perfringens* cultures were harvested under various growth and stress conditions, including mid exponential and stationary growth phases, O_2_ exposure and H_2_O_2_ exposure in BHI broth supplemented with glucose. Individual cultures were quenched in triplicate at mid-exponential phase (OD600 0.8-1.2), and late stationary phase (OD600 2.8-3.0). To measure the response of *C. perfringens* to oxidative stress, mid-exponential cultures were flushed with 20% O_2_ for 10 min, then incubated at room temperature for 30 minutes with agitation (200 rpm) to allow permeation of O_2_ into the media prior to quenching. A negative control without O_2_ exposure was also incubated for 30 min at room temperature with agitation before quenching. To understand response to peroxide, cultures were treated with H_2_O_2_ to a final concentration of 1 mM, alongside a negative control without H_2_O_2_, and incubated at room temperature for 30 minutes prior to quenching. After exposure, cultures were normalised to OD_600_ 0.5, quenched via addition of 10 mL pre-reduced −20 °C 3:2 glycerol-saline solution, before centrifugation (5810R Eppendorf) at −9°C for 30 min at 4500 rpm. For transcriptomics preparation, the cell pellets were washed once in 1 mL −20 °C 1:1 glycerol-saline solution, centrifuged for 10 min under the same conditions and the supernatant removed prior to storage at −80 °C. Cells were lysed and RNA extraction was performed using an RNeasy Kit (QIAGEN) as previously described (21). RNA and DNA concentration was determined using a Qubit 4 Fluorometer (Thermo Fisher Scientific) as per the manufacturer’s protocol. Samples were stored at −80 °C until Illumina NextSeq 2000 sequencing (100 bp PE) at the Hudson Genomics facility (Hudson Institute of Medical Research). The quality of raw fastq reads was assessed using FastQC and MultiQC (44, 45). Adapters and PhiX sequences were trimmed using BBDuk from BBTools suite (v38.51) (36). Expression was quantified using Salmon (v1.10.3) using a reference transcriptome generated via gffread from gff3 file produced by Prokka annotation (v1.13) (47–49). Differential expression analysis was performed using EdgeR (Galaxy Version 3.36.0+galaxy4) (50) (**Table S7**).

### Proteomics

Cells were prepared as outlined for transcriptomics though final cell pellets were washed twice with 10 mL of chilled 1 × phosphate buffered saline (PBS), centrifuged at 4500 rpm for 10 minutes, before the supernatant was discarded and cells were stored at −80 °C. Samples were submitted to the Monash Proteomics & Metabolomics Platform for label-free quantification (LFQ). To lyse the cells and denature the proteins, cell pellets were resuspended and boiled in 5% (w/v) SDS and 100 mM Tris-HCl at 95 °C for 10 min. Samples were then sonicated (Qsonica Q125) in 3 × 30 s bursts with cooling on ice between. Cellular debris was pelleted via centrifugation and the lysates clarified using S-Trap micro columns in accordance with manufacturer protocols (51). Samples were incubated in Tris(2-carboxyethyl)phosphine (TCEP) and 2-Chloroacetamide (CAA) at 95 °C for 5 min for disulphide bond reduction and alkylation. Proteins were proteolytically digested overnight in trypsin at a 1:25 (w/w) enzyme to protein ratio. Digested peptides were eluted and acidified to 1% with trifluoroacetic acid before desalting on StageTips packed with SDB-RPS (52). Before LC-MS analysis, all samples were spiked with Indexed Retention Time (iRT) peptides (Biognosys). Final peptide concentrations were quantified via A205 (NanoDrop One, Thermo Fisher Scientific) 1000 ng of peptide was loaded onto an Acclaim PepMap RSLC analytical column (75 µm × 50 cm, C18, 2 µm, 100 Å).

Peptides were analysed on a Vanquish Neo nanoLC system (Thermo Scientific) coupled to an Orbitrap Exploris 480 mass spectrometer equipped with FAIMS Pro. Peptides were separated over a 120 min linear gradient increasing buffer B (80% acetonitrile, 0.1% formic acid). Data were acquired using data-dependent acquisition (DDA) with an in-house LFQ-optimized method and dual FAIMS compensation voltages (−45/−65 V). Raw outputs were processed in FragPipe (v22.0) with MSFragger (v4.1), IonQuant (v1.10.27) and Philosopher (v5.10). Database searches used the *C. perfringens* proteome (UP000001823; strain ATCC 13124 / DSM 756 / JCM 1290 / NCIMB 6125 / NCTC 8237 / Type A; generated 21-Aug-2024) plus a common contaminants database. A standard label-free quantification match-between-runs (LFQ-MBR) workflow was applied, employing the IonQuant (53) and the MaxLFQ method of protein abundance calculations (54). Cysteine carbamidomethylation was set as a fixed modification; methionine oxidation and protein N-terminal acetylation were variable. Two missed cleavages were allowed, and precursor/fragment tolerances were set as 20 ppm. Peptide and protein identifications were filtered to 1% FDR. Protein-level LFQ intensities were analysed with LFQ-Analyst (*Monash Analyst Suites)* (55) (**Table S8**).

### Recombinant protein expression and *in vitro* H_2_ production assays

Genes encoding the four [FeFe]-hydrogenases from *C. perfringens* were codon optimized for expression in *E. coli* and cloned into pET-22b(+) using restriction sites *Nde*I and *Bam*HI. Chemically competent *E. coli* BL21(DE3) cells were transformed using the constructs to express the apo forms of the hydrogenases lacking the di-iron subsite of the H-cluster. Duplicate starter cultures were grown overnight in 5 ml LB medium containing 100 μg ml^−1^ ampicillin at 37 °C. 4 mL of these cultures were subsequently used to inoculate 400 ml of M9 medium (22 mM Na_2_HPO_4_, 22 mM KH_2_PO_4_, 85 mM NaCl, 18 mM NH_4_Cl, 2 mM MgSO_4_, 0.1 mM CaCl_2_, 0.4% (w/v) glucose) containing 100 μg ml^−1^ ampicillin. Cultures were grown at 37 °C and 150 rpm until reaching an OD_600_ of approximately 0.4 to 0.6. Protein expression was induced by the addition of 0.1 mM FeSO_4_ and 1 mM IPTG. Induced cultures were incubated at 20 °C and 150 rpm for approximately 15 h. Cells were thereafter collected by centrifugation at 4,424 × *g* for 10 mins at 4 °C. Cells were resuspended in 1 mL M9 medium and sparged with N_2_ before being transferred to the glovebox (MBraun, O_2_ concentration < 0.5 ppm). 0.5 mL of this was centrifuged at 11,337 × *g* and washed 2 times with 1 mL Tris-HCl buffer (100 mM Tris, 150 mM NaCl, pH 7.5). Pellets were resuspended in 0.5 mL lysis buffer (30 mM Tris-HCl, 0.2 % (v/v) Triton X-100, 0.6 mg mL^-1^ lysozyme, 0.1 mg mL^-1^ DNAse, 0.1 mg mL^-1^ RNAse). Cell lysis was performed by three cycles of freezing/thawing in liquid N_2_ and the supernatant was recovered by centrifugation at 18,000 × *g* for 10 min. 0.38 mL supernatant was then diluted to 1.8 mL in potassium phosphate buffer (100 mM, pH 6.8) containing 1 % (v/v) Triton X-100 followed by addition of 7.5 µM of the [2Fe]adt subsite mimic and 30 min incubation in room temperature. The subsite mimic, (Et_4_N)_2_[Fe_2_(μ-SCH_2_NHCH_2_S)(CO)_4_(CN)_2_] ([2Fe]adt), was synthesized in accordance with previous protocols with minor modifications and verified by Fourier transform infrared spectroscopy (56, 57). The mixture was placed in a sealed vial and H_2_ production was initiated by addition of 0.2 mL of a methyl viologen/sodium dithionite mixture (100 mM / 200 mM respectively, final concentration 10 mM and 20 mM, respectively). Reactions were incubated in 37 °C for 15 min. H_2_ production was then determined by analysing the reaction headspace using a PerkinElmer Clarus 500 gas chromatograph equipped with a thermal conductivity detector and a stainless-steel column packed with molecular sieve (60/80 mesh). The operational temperatures of the injection port, oven and detector were 100 °C, 80 °C and 100 °C, respectively. Argon was used as carrier gas at a flow rate of 35 ml min^−1^.

### Lysate preparation, Native PAGE and hydrogenase activity

Thawed *C. perfringens* samples were transferred into the anaerobic chamber and 2 mL of pre-reduced lysis buffer was added (50 mM Tris-HCL, 150 mM NaCl, pH 8.0) and resuspended. The cell suspension was transferred to 15 mL centrifuge tube, and half a protease cOmplete inhibitor^TM^, 10 μg/mL of DNase, 50 μg/mL lysozyme were added, and samples were subjected to five rounds of anaerobic sonication at 20-50% amplitude. Cell lysates were sealed before removal from the anaerobic chamber and clarified via centrifugation at 6000 × *g* at 10 °C for 30 min. Following centrifugation, samples were transferred to the anaerobic chamber, and supernatants were collected and protein concentration was determined using a Bradford assay. Following Bradford assay, aerobic lysate samples were either exposed to ambient air for 1 hour, or allowed to remain anaerobic. Both anaerobic and aerobic samples were normalised to 15 μg of total protein and loaded onto NativePAGE^TM^ 3-12%, Bis-Tris, 1.0 mm, Mini Protein 10 well Gel (Invitrogen) with NativePAGE^TM^ running buffer and electrophoresed under anaerobic conditions. Following electrophoresis, activity staining was performed for both native gels. The gels were incubated overnight at 37 °C under an atmosphere of 99.999% H_2_ in the presence of 5 mM methyl viologen, 1 mM 2,3,5-triphenyltetrazolium chloride (TTC), and 2 mM DTT. Red bands signifying the reduction of TTC indicated hydrogenase activity.

### Native purification

The frozen cells (40 g) were rapidly thawed and transferred to the Coy anaerobic chamber. Cells were lysed by adding 150 mL lysis buffer (50 mM Tricine, 10% glycerol, 2 mM DTT, pH 8.0). The cell lysate was homogenized using a 40 mL Dounce homogenizer (Kontes Glass Co.), followed by cell disruption using an Avestin EmulsiFlex-C5 high-pressure homogenizer, for a total of four passes between 1000 - 1500 bar. Lysate was clarified by centrifugation (18,000 × *g*, 1 h, 4 °C), and transferred to the anaerobic chamber. Supernatant was added into pre-reduced ultracentrifuge vials and ultracentrifuged at 38,000 × *g* for 2 h at 4 °C. All subsequent steps were carried out under an anaerobic N_2_:H_2_ (97:3) atmosphere, unless otherwise specified. The resultant supernatant was filtered through a 0.2 µm filter and half of the sample (to prevent overloading the column) was applied to a 10 mL DEAE fast-flow column (Cytiva), previously equilibrated with lysis buffer. After loading, the column was washed with five column volumes (CV) of lysis buffer. A stepwise NaCl gradient (0.1, 0.2, 0.25, 0.3, 0.5 and 1 M) was applied using a peristaltic pump (Cytiva Peristaltic Pump P-1), and three 10 mL fractions were collected for each concentration. Fractions were visualized through SDS-PAGE. In parallel, 20 µL from each fraction was added to PCR tubes (Corning Life Sciences) for the hydrogenase activity assay, followed by 100 µL of 50 mM Tris/HCl (pH 7.6) supplemented with 2 mM DTT and 5 mM methyl viologen. The tubes were placed in a 1 L pressure-resistant DURAN bottle, sealed with a black rubber stopper (Ochs Laborbedarf) and GL 45 open-top screw caps (Corning® high-temp PBT) and removed from the anaerobic chamber. The gas phase of the bottle was exchanged for 99.999% pure H_2_ leaving a slight positive pressure. The reaction was performed statically at 37 °C in the dark and the active fractions were identified by the H_2_-dependent reduction of methyl viologen, observed as a colour change. Reaction was stopped by opening the bottle in a fume hood. Hyd1 eluted between 10% - 25% NaCl, as determined by hydrogenase activity. The pooled fractions (∼80 mL) were concentrated with a 30-kDa-cutoff centrifugal concentrator (Merck Millipore) to 7 mL outside the anaerobic chamber, diluted with 100 mL lysis buffer and filtered through a 0.2 µm filter inside the anaerobic chamber. The filtered sample was loaded onto a 5 mL Q Sepharose high-performance column (Cytiva) inside the anaerobic chamber, and a gradient of 0-0.35 M NaCl was applied for 45 min with a flow rate of 1 mL min^-1^ using the ÄKTA pure fast protein liquid chromatography system (Cytiva) outside the anaerobic chamber. Fractions of 1.5 mL were collected. Hyd1 eluted between 0.223 – 0.273 M NaCl. The remaining half after the ultracentrifuge was loaded onto a 10 mL DEAE fast-flow column (Cytiva) inside the anaerobic chamber as described above and the Hyd1 eluted between 10% - 25% NaCl. The pooled fractions were concentrated with a 30-kDa-cutoff centrifugal concentrator up to 25 mL outside the anaerobic chamber and diluted with 300 mL of lysis buffer and filtered through a 0.2 µm filter inside the anaerobic chamber. The filtered sample was loaded onto a 10 mL Q Sepharose high-performance column (Cytiva) inside the anaerobic chamber. Then the column was washed with 5 CV of lysis buffer, and a gradient of 0-0.4 M NaCl was applied for 70 min with a flow rate of 1 mL min^-1^ using ÄKTA pure outside the anaerobic chamber. Fractions of 1.5 mL were collected. Hyd1 eluted between 0.264 – 0.289 M NaCl. Active fractions of both Q sepharose columns were pooled together and diluted 10-fold with lysis buffer and filtered through a 0.2 µm filter outside the anaerobic chamber. The filtered sample was loaded onto a 5 mL Q Sepharose high-performance column outside the anaerobic chamber. The column was washed with 5 CV of 0.15 M NaCl, and the elution was performed with a gradient of 0.15-0.3 M NaCl over 45 min at a flow rate of 1 mL min^-1^, collecting 1 mL fractions outside the anaerobic chamber. Hyd1 eluted between 0.248 – 0.287 M NaCl, and the corresponding fractions were pooled. The pool was concentrated to a final volume of 300 µL in a 100-kDa-cutoff concentrator (6 ml, Merck Millipore). The sample was injected into a Superdex 200 Increase 10/300 GL column (GE Healthcare) (3x 100 µL), equilibrated in storage buffer (25 mM Tris-HCl, pH 7.6, 10% (v/v) glycerol). Elution was performed at a flow rate of 0.25 mL min^-1^ and 0.3 mL fractions were collected. Hyd1 eluted in three Gaussian peaks at an elution volume of 13.02, 13.29 and 13.2 mL. The fractions containing the hydrogenase were combined and diluted with 3 mL lysis buffer (50 mM Tricine pH 8.0) outside the anaerobic chamber. The fractions from the three peaks were loaded onto a 1 mL Capto^TM^ HiRes Q 5/50 column previously equilibrated with lysis buffer (50 mM Tricine pH 8.0) outside the anaerobic chamber. After loading, the column was washed with 5 CV of 0.13 M NaCl, and a gradient of 0.13-0.25 M NaCl was applied over 70 min at a flow rate of 0.4 mL min^-1^ outside the anaerobic chamber. Fractions of 0.5 mL were collected, and the peaks eluting 0.2545 - 0.2689 M NaCl were pooled based on hydrogenase activity. Pooled samples were concentrated as before. A total of 38.4 µg of enriched Hyd1 was obtained. Enriched Hyd1 was immediately used for the enzyme assays and native gels. The remaining sample was aliquoted, and flash frozen in liquid N_2_ and stored at -80 °C. The identity of Hyd1 was confirmed by mass spectrometry.

### Enzymatic H_2_ production assay

Hydrogenase activity was measured as methyl viologen dependent H_2_ evolution in 5 mL headspace vials (LLG Labware) sealed with grey butyl rubber stoppers and aluminium crimps. All reagents were degassed with pure N_2_ for 10 min before use, and the N_2_ atmosphere was maintained during reagent addition. Each 1 mL reaction contained 800 µL Tris buffer (100 mM Tris-HCl, 150 mM NaCl, pH 8.0), 0.5 µM Hyd1 and 25 mM methyl viologen. Reactions were started by adding freshly prepared sodium dithionite to a final concentration of 100 mM, after which the vials were incubated statically at 37 °C for 20 min in the dark. Hydrogenase activity was assessed by measuring H_2_ production in the vial headspace using a gas chromatograph as above equipped with a pulsed discharged helium ionisation detector. H_2_ was quantified against a calibration curve, converted to nmol using the headspace volume, corrected for no protein controls and expressed as 950 nmol H_2_ min^-1^ mg^-1^ protein. Assays were performed in technical triplicate.

### Peroxide resistance assay

Viability counts were used to determine peroxide resistance of Δ*hyd2* relative to Wildtype as described previously (58). Wildtype and Δ*hyd2 C. perfringens* strains were grown to mid-exponential phase (OD_600_ 0.8-1.2) and stationary phase (24 h), split into 10 mL aliquots and treated with 500 μM of H_2_O_2_ or the equivalent volume of H_2_O as a negative control. Cultures were subsequently incubated for 30 min at 37 °C, followed by serial dilution and plating onto BHI agar. Colony counts (CFU/mL) were performed after overnight incubation in anaerobic conditions and the percentage survival was calculated.

### Competitive survival assay

A co-culture competition assay performed to determine the fitness loss between wildtype and Δ*hyd2 C. perfringens*. Quadruplicate 30 mL cultures were set-up as previously described; however, the BHI broth was co-inoculated with both wildtype and Δ*hyd2 C. perfringens* exponential phase (OD_600_ 0.8-1.2) cultures to a starting concentration of OD_600_ 0.025. Samples were taken for CFU counts immediately following inoculation to confirm starting ratios between wildtype and Δ*hyd2 C. perfringens* (beginning), as well as during exponential (OD_600_ 0.8-1.2), stationary (24 h) and late stationary phases (48 h). At each phase, 1 mL aliquots were aseptically removed from each vial with a sterile gas-tight syringe and diluted to 10^-7^ in BHI diluent (80% dH_2_O, 20% BHI) and plated onto thiamphenicol BHI with and without erythromycin to determine the ratio of Δ*hyd2* to wildtype *C. perfringens* in the culture at each point. The number of colonies growing on BHI containing erythromycin was divided by the total number of colonies to attain the proportion of *C. perfringens* Δ*hyd2* in the culture compared to wildtype *C. perfringens*.

## Results

### *Clostridium perfringens* has four widespread and highly conserved hydrogenases

To understand how widespread and conserved hydrogenases are in *C. perfringens* isolates, we conducted a pangenome analysis of a curated list of 573 genomes. These genomes encompass *C. perfringens* from different geographic origins (Africa, USA, China, UK, France, Italy, Australia) and settings (human, animal, food and environmental samples), and associated with different disease states (necrotic enteritis, gastroenteritis, wound, healthy/commensal). Homology based screening of the genomes using the hydrogenases from the gut commensal isolate CC01445 indicated that hydrogenases were represented within the core genome (*hyd1* (99.7%), *hyd2* (95.1%), *hyd3* (99.8%), *hyd4* (95.1%)) (**Figure 1A)**. Clade specific loss of *hyd2* and *hyd4* were noted, and further investigation showed that this loss was not associated with specific isolation source or geographic location. The amino acid sequence of each hydrogenase in the panel of genomes was also highly conserved when compared to the reference sequences (Hyd1 97.7-100%, Hyd2 91.4-100%, Hyd3 97.4-100%, Hyd4 98.6-100% amino acid identity).

**Figure 1.**
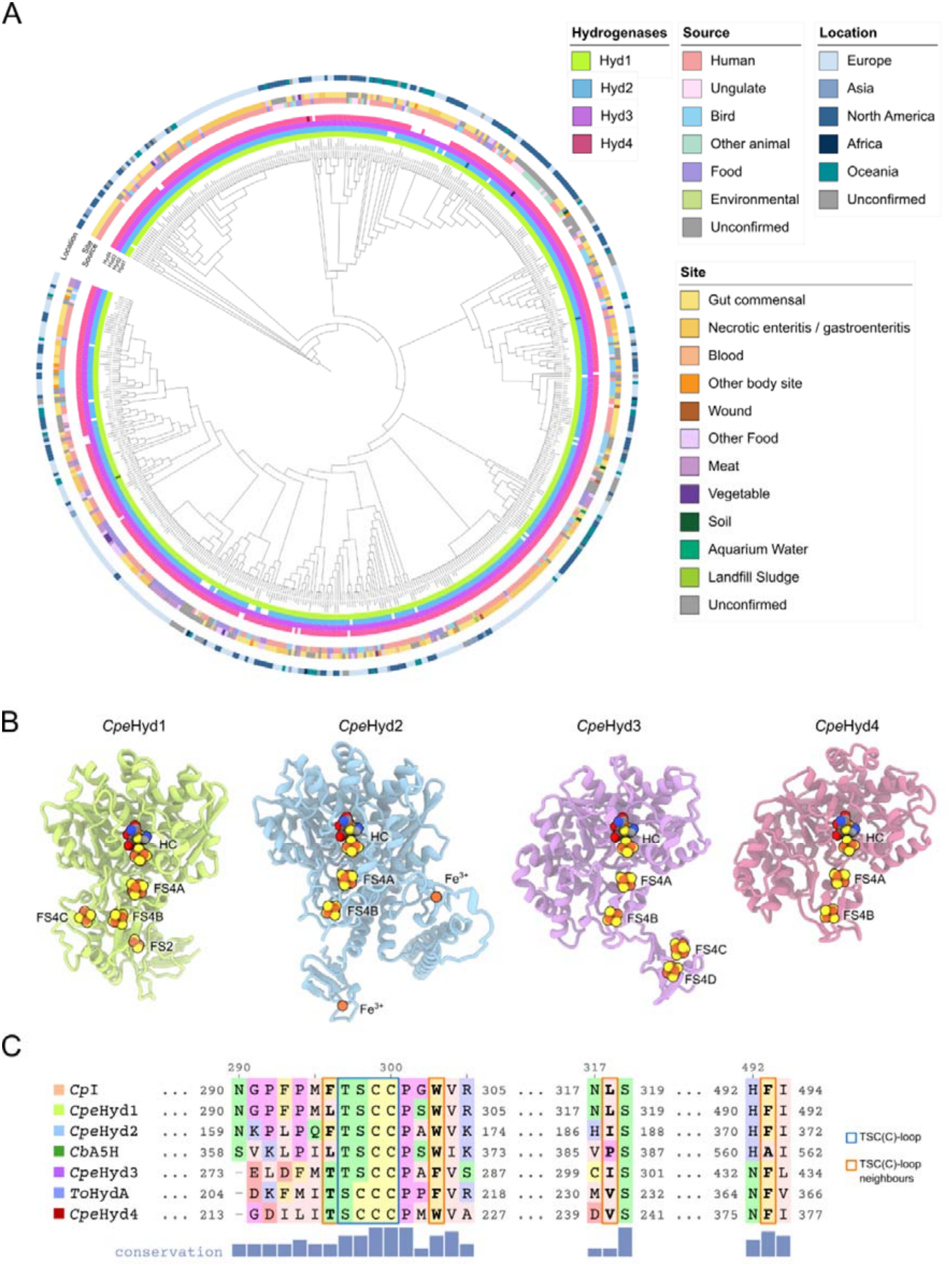
Hydrogenase presence across diverse *C. perfringens* and structural modelling. (A) Maximum-likelihood phylogenetic tree of 573 *C. perfringens* genomes adorned with rings indicating presence or absence of hydrogenases, isolation source and site, and geographical location. The phylogenetic tree was constructed using GTDB-tk de_novo_wf (with default settings using FastTree, WAG model, SH-like local support), ignoring branch lengths and rooted to the outgroup of *Clostridium baratii* before subsequent pruning. (B) AlphaFold3 predicted structures of [FeFe]-hydrogenases Hyd1 to Hyd4 from CC01445. Positions of H-clusters and iron-sulfur clusters were modelled using AlphaFold3. Abbreviations: H-cluster (HC), [4Fe-4S] iron-sulfur cluster (FS4), [2Fe-2S] iron-sulfur cluster (FS2). (C) Multiple sequence alignment of the TSC loop and stabilizing residues from O_2_-sensitive (CpI), O_2_-tolerant (Cb5AH, ToHydA) and *C. perfringens* hydrogenases (CpHyd1-4).

We ran AlphaFold3 predictions on the hydrogenases from CC01445 to gain further insights into the structural differences and potential functions of the four hydrogenases (**Figure 1B**). [FeFe]-hydrogenases often have diverse sets of additional domains fused to the hydrogenase catalytic domain, termed the ferredoxin-like domain (F-domain) (59). The predicted structures for all four hydrogenases in *C. perfringens* CC01445 had distinct F-domains, which suggested they may each have distinct functional roles within the cell. Hyd1 had a highly similar predicted structure to other canonical group A1 hydrogenases, such as the prototypical [FeFe]-hydrogenase CpI of the free-living anaerobe *Clostridium pasteurianum* (60). The other group A hydrogenase, Hyd2, contained a flexible linker connected to a rubrerythrin domain flanked by two small rubredoxin domains. This domain architecture has been reported previously (6, 11), and the rubrerythrin domain is expected to homodimerise while chelating two Fe ions (oxidation state II or III), which forms the catalytic site for H_2_O_2_ reduction (61). The group B [FeFe]-hydrogenases, Hyd3 and Hyd4, had similar F-domain structures, but differed by the presence of an additional ferredoxin-like domain in Hyd3. Hyd3 is similar to the predicted structure of the H_2_-evolving group B [FeFe]-hydrogenase from *Bacteroides thetaiotaomicron* (21). The residues required for O_2_-tolerance in the archetypal O_2_-stable group B [FeFe]-hydrogenase M2a ToHydA from *Thermosediminbacter oceani* (23), specifically the additional cysteine residues or the residues required for TSCCCP loop flexibility and subsequent protection of the H-cluster, were partially identified in the predicted structure of Hyd4 (**Figure 1C, Figure S2**). Additionally, the Group A1 hydrogenase Hyd1 contained a stabilizing L296 residue similar to the L364 residue from the O_2_-stable Cb5AH, but was otherwise similar to the O_2_-labile hydrogenase CpI (**Figure 1C**) (62). Taken together, these results highlight that these hydrogenases are highly prevalent across a range of isolates and are structurally distinct, suggesting that they likely play different roles within the cell.

### *Clostridium perfringens* hydrogenases show differential expression and production in response to growth and stress

To better understand how these hydrogenases are integrated into wider *C. perfringens* metabolism and physiology, we investigated the transcriptional and proteomic changes of each enzyme during growth and under stress. Samples were harvested at both exponential and stationary growth phases, and in the presence and absence of stress conditions including exposure to ambient oxygen for 30 mins or 1 mM peroxide. Relative transcriptomic and proteomic responses were analysed with a focus on the four hydrogenases. *hyd1* was constitutively expressed across all tested conditions, and showed the highest absolute expression (10.0 CPM at exponential phase) of the four hydrogenases encoded by this strain (**Figure 2A**), likely reflecting its central role in redox balancing during fermentative growth. These findings were supported by proteomics, where Hyd1 was consistently the most abundant hydrogenase, and was significantly but modestly increased during active growth (2.0-fold change) (**Figure 2B**).

**Figure 2.**
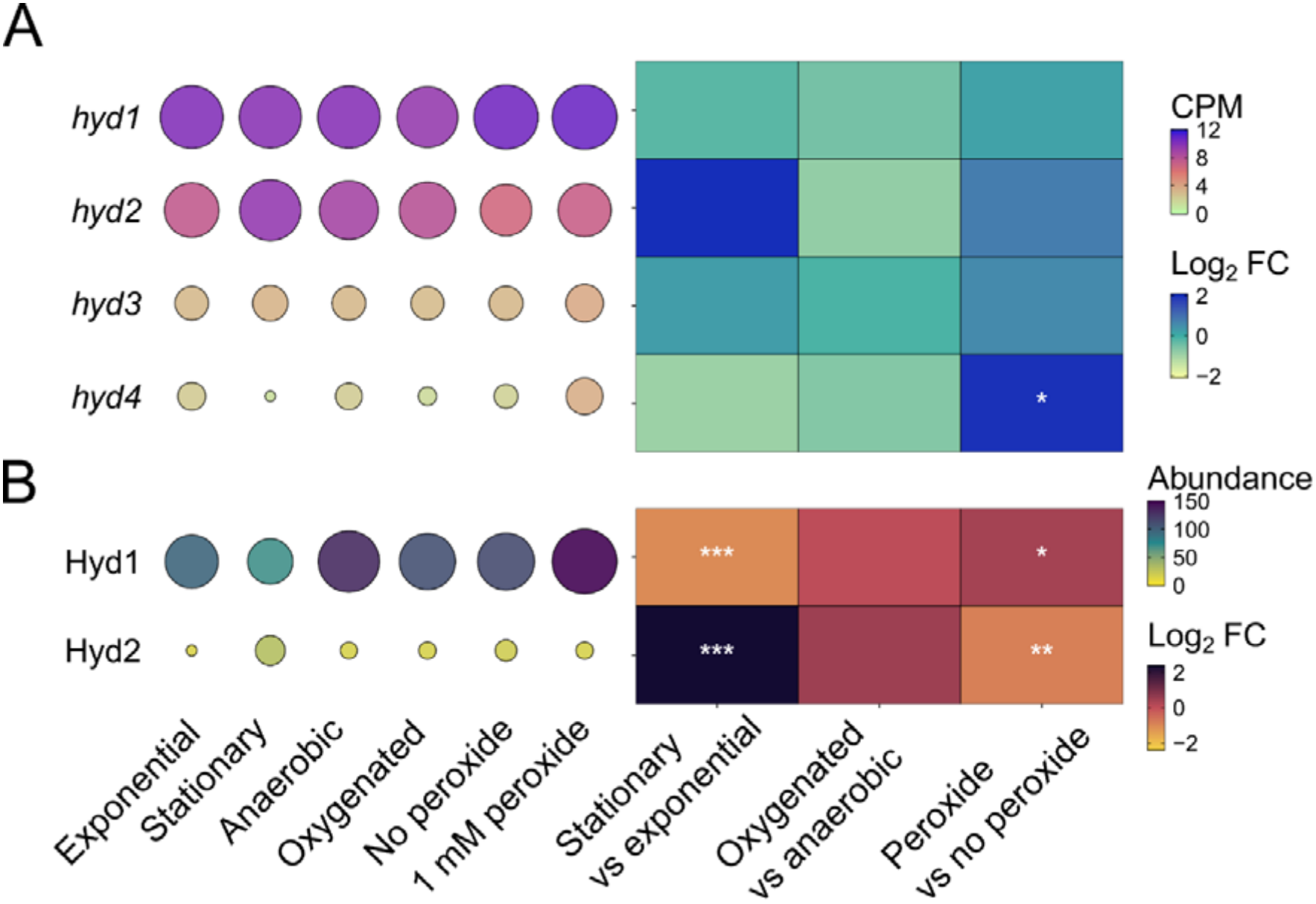
Absolute and relative expression and abundance of *C. perfringens* hydrogenases during growth and stress conditions. (A) Transcriptomics of *C. perfringens* under different conditions. Bubbles indicate absolute expression (counts per million) and heatmaps indicate relative expression (log_2_FC) of [FeFe]-hydrogenases in *C. perfringens* during different growth phases and after exposure to oxygen or oxidative stress conditions (exponential phase). (B) Proteomics of *C. perfringens* under different conditions. abundance and relative abundance (log_2_FC) of hydrogenases during different growth phases and after exposure to oxygen or oxidative stress conditions (exponential phase).*FDR≤0.05, **FDR≤0.01, ***FDR≤0.001. Size of the bubbles indicates transcript or peptide abundance.

Of the other three hydrogenases, only Hyd2 appears to be produced under the six conditions tested. The *hyd2* gene was highly expressed in all treatments, albeit less than *hyd1* (7.51 CPM at exponential phase) (**Figure 2A**). *hyd2* showed a 4.0-fold change in expression during stationary growth relative to exponential growth, though this increase was not statistically significant (FDR = 0.055). Additionally, *hyd2* expression was not changed after peroxide or oxygen exposure (**Figure 2A**). Hyd2 abundance significantly increased at stationary phase (log_2_FC 2.4) and interestingly decreased after peroxide exposure (log_2_FC - 0.815) (**Figure 2B**). By contrast, the two group B [FeFe]-hydrogenases, *hyd3* and *hyd4*, showed low expression in all conditions tested (3.13 CPM and 2.43 CPM at exponential), and were below the limit of detection for shotgun proteomics, suggesting that they were not involved in growth, or tolerance of oxygen or peroxide stress under the tested conditions.

### *C. perfringens* group A1 [FeFe]-hydrogenases are active and O_2_ stable

We next examined the biochemical activities of the four hydrogenases. To test whether the four hydrogenases bind the catalytic H-cluster and produce H_2_ we heterologously expressed each enzyme in *Escherichia coli* BL21(DE3), and matured them under anaerobic conditions using the synthetic mimic [2Fe]^adt^ ([Fe_2_(azadithiolate)(CO)_4_(CN)_2_]^2−^), and measured H_2_ production of cell lysates using gas chromatography. Each enzyme produced H_2_ above background levels indicating they were mature and active (**Figure 3A**). The highest activity was seen for the group B [FeFe]-hydrogenase Hyd3, followed by the group A1 [FeFe]-hydrogenase Hyd1, whereas Hyd2 and Hyd4 produced low amounts of H_2_ albeit still above background levels. The H_2_ production observed for each hydrogenase should not be considered as specific activities as there is likely variability in the efficiency of heterologous expression, folding, and maturation of these enzymes. Nevertheless, these data illustrate that *C. perfringens* encodes four functional [FeFe] hydrogenases that can actively produce hydrogen *in vitro*.

**Figure 3.**
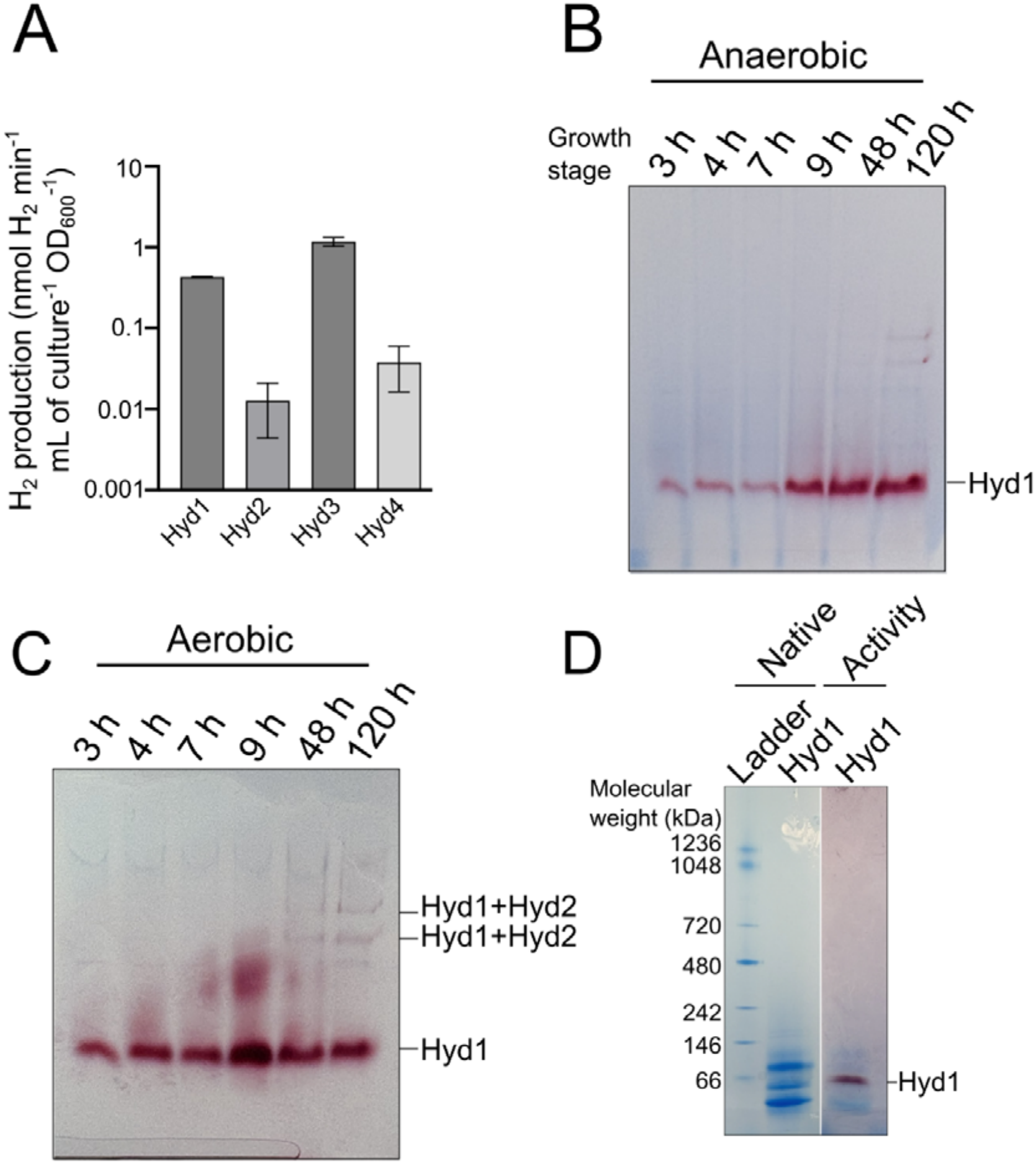
Native-PAGE and hydrogenase activity assays show *C. perfringens* Hyd1 retains activity in lysates exposed to ambient oxygen and after aerobic native purification. (A) H_2_ production monitored from cell lysates in *E. coli* BL21(DE3) cells expressing group A1 and B [FeFe] hydrogenases from *C. perfringens*. All cell lysates were activated by addition of [2Fe]^adt^. H_2_ was measured by gas chromatography (GC) after addition of methyl viologen and dithionite to activated cell lysates. Activities are normalized for the number of cells used (nmol H_2_ min^−1^ mL^-1^ OD_600_^−1^) and error bars indicate standard deviation from biological duplicates. (B) Native-PAGE hydrogenase activity staining of cell extracts (15 µg loaded per well) from different growth stages (3-120 hours). Hydrogenase activity staining of cell extracts prepared and maintained under strictly anaerobic conditions. (C) Hydrogenase activity staining of cell extracts that were exposed to air for one-hour prior loading on the native gel. (D) Native-PAGE and activity staining of natively enriched *C. perfringens* Hyd1 purified under aerobic conditions (10 µg loaded).

Having inferred from our transcriptomics data that *C. perfringens* predominantly expresses the group A1 [FeFe]-hydrogenase *hyd1 in vivo*, we next examined whether it was responsible for H_2_ production under the tested growth conditions. Cells were harvested across different growth phases, from mid-exponential to late stationary phase, and cell extracts were separated by Native PAGE, followed by in-gel hydrogenase activity staining. A prominent band was observed across all time points, alongside several higher molecular weight bands that showed weaker activity (**Figure 3B, 3C**). Hydrogenase activity was strongest at 9 hours post inoculation, and mass spectrometry confirmed the identity of the prominent band as Hyd1. Both Hyd1 and Hyd2 were also detected in the less prominent, higher-molecular-weight bands during late stationary phase, consistent with the expression profile of Hyd2. However, activity of Hyd2 could not be definitively confirmed due to the co-migration of the highly active Hyd1 enzyme. Similar to the proteomics and transcriptomics data, the group B hydrogenases Hyd3 and Hyd4 were not identified in either aerobic or anaerobic activity assays, despite being active when heterologously produced *in vitro* (**Figure 3A**). These findings corroborate previous genetic work that Hyd1 mediates H_2_ production and enhances growth of the *C. perfringens* type A strain, 13; (associated with gas gangrene) (5). However, for our commensal strain, we could neither delete *hyd1* by allelic exchange mutagenesis nor disrupt it with a group II intron, suggesting it is essential for growth.

As *C. perfringens* is relatively aerotolerant, we next wanted to understand the capacity of Hyd1 to recover from oxygen exposure. To do so, cell lysates were prepared anaerobically, and either exposed to ambient oxygen for 1 hour or allowed to remain anaerobic. Native PAGE of cell lysates coupled with activity staining under anaerobic conditions showed that hydrogenase activity in both samples was comparable, if not higher in the oxygen exposed sample. We natively enriched Hyd1 from *C. perfringens* and confirmed it was highly active under anaerobic conditions, and able to produce hydrogen *in vitro* (**Figure 3D, Table S9**). Additionally, after purification in aerobic conditions the hydrogenase was able to recover and retained activity for a week, suggesting that it may be able to adopt a O_2_-stable confirmation (**Figure 3D**).

### Group A [FeFe]-hydrogenase-rubrerythrin chimera protects *C. perfringens* from oxidative stress and requires both enzymatic domains for competitive fitness

We next sought to determine the role of Hyd2, containing a group A [FeFe]-hydrogenase domain linked to a rubrerythrin domain. A previous study showed that Hyd2 purified from *E. coli* was capable of reducing peroxide *in vitro* (11), suggesting it may have a role in oxidative stress mitigation. To do so, we constructed an isogenic Δ*hyd2* deletion mutant in the gut commensal isolate (21, 26), and measured growth, hydrogen production and peroxide resistance. Compared to wild-type *C. perfringens* (WT), the Δ*hyd2* mutant showed a similar growth rate (average 52 mins doubling time vs average 48 mins doubling time *p* = 0.36 t-test) and yield (WT OD_max_ 3.45, mutant OD_max_ 3.52 *p* = 0.72 t-test) (**Figure 4A**). H_2_ production was also unaffected by mutation (**Figure 4B**), indicating this hydrogenase is likely not involved in hydrogenogenic fermentation.

**Figure 4.**
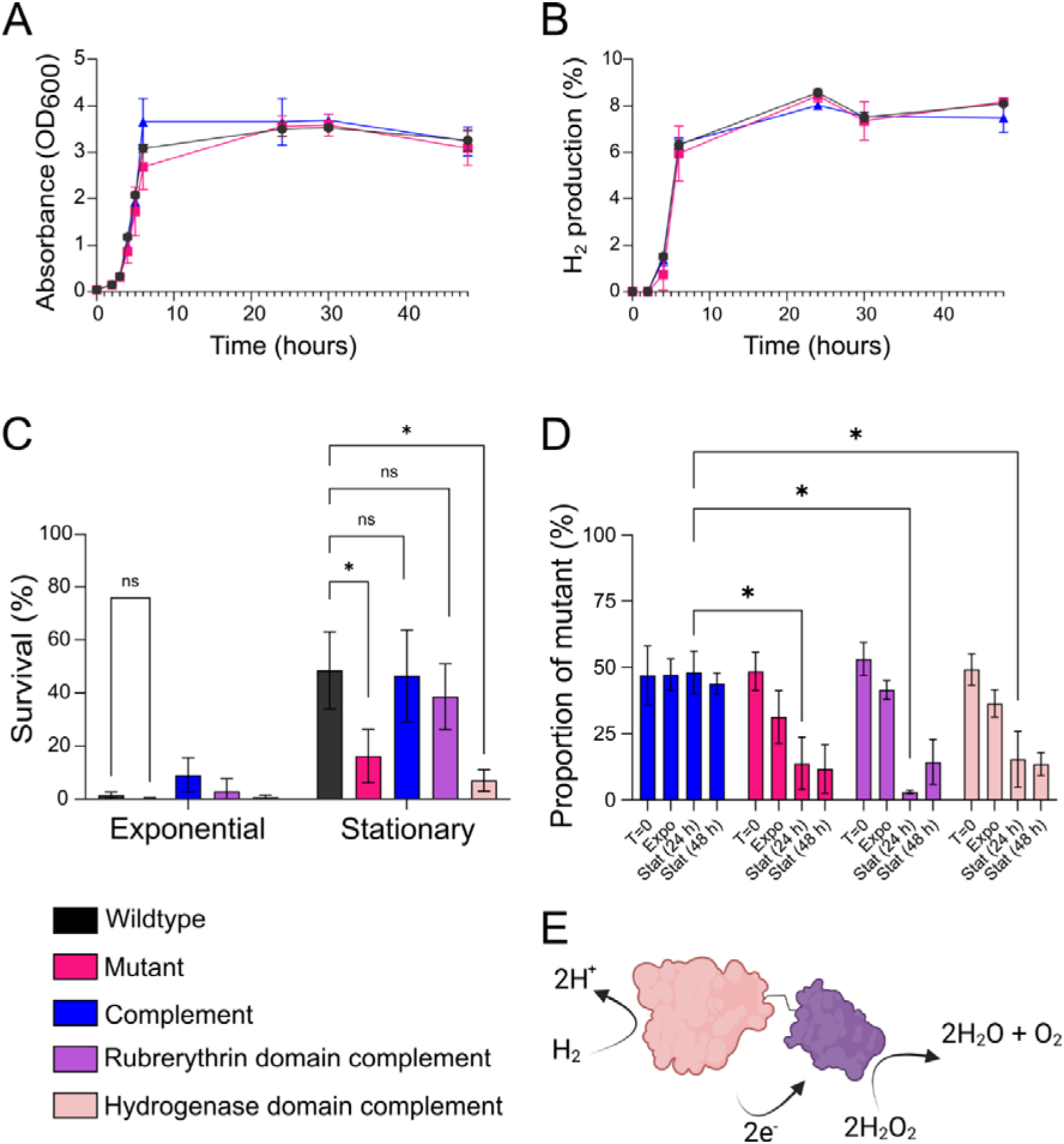
Hyd2 is important for survival during stationary growth and upon exposure to peroxide. (A) Growth and (B) H_2_ production by *C. perfringens* wildtype and Δ*hyd2* mutant. (C) Peroxide survival challenge in *C. perfringens* Wildtype (black) and Δ*hyd2* complemented with empty vector (hot pink), or plasmids expressing full-length *hyd2* (blue), hydrogenase (purple) or rubrerythrin (light pink) domains. (D) Co-culture competition assay between *C. perfringens* Wildtype and Δ*hyd2* mutant complemented with full-length *hyd2* (blue), empty vector (hot pink), hydrogenase (purple) or rubrerythrin (light pink) domains. (E) Diagram of Hyd2 H_2_O_2_ mitigation - hydrogenase domain in light pink, rubrerythrin domain in purple.

By contrast, deletion of *hyd2* resulted in a marked increase in peroxide sensitivity (**Figure 4C**). The WT yielded significantly more viable cells (48.52 ± 12.6%) when compared to the mutant (16.29 ± 8.6%; *p* = 0.01), particularly at stationary phase. The survival defect induced by oxidative stress was rescued upon complementation with WT *hyd2* gene (46.425%, *p* = 0.86). To support our hypothesis that hydrogen oxidation via the [FeFe]-hydrogenase domain supplies electrons to the rubrerythrin domain for peroxide reduction, we complemented Δ*hyd2* with only the hydrogenase or rubrerythrin domain. The [FeFe]-hydrogenase domain did not alleviate the peroxide sensitivity phenotype of Δ*hyd2* (7% *p* = 0.008 t-test) (**Figure 4C**). The rubrerythrin domain however restored the WT phenotype (38.6% *p* = 0.38 t-test), suggesting that the hydrogenase domain is not essential for peroxide reduction.

To further investigate the contribution of both the hydrogenase and rubrerythrin domains to survival, we performed competitive co-cultures of WT and Δ*hyd2* or Δ*hyd2* complemented derivatives and measured changes in viability over time (**Figure 4D**). Compared to WT, Δ*hyd2* showed a significant survival defect when grown in a competitive culture, particularly during stationary phase (48.1% vs 13.8% *p* = 0.002). Notably both the hydrogenase (15.4% p = 0.003) and the rubrerythrin (3.1% p = 0.001) domains were required for competitive fitness even in the absence of exogenous hydrogen peroxide (**Figure 4D**). Collectively these data illustrate the importance of Hyd2 for the mitigation of peroxide-mediated oxidative stress in *C. perfringens* and demonstrate that each domain of this protein is important for fitness, suggesting that H_2_ derived electrons are critical for peroxide mitigation in a competitive environment (**Figure 4E**).

## Discussion

Bacteria from the genus *Clostridium* often encode multiple, highly diverse hydrogenases (10). *C. perfringens* encodes four [FeFe]-hydrogenases, but the function of these hydrogenases has not been thoroughly characterised. Here we show that the four [FeFe]-hydrogenases of *C. perfringens* are functional, capable of producing H_2_ *in vitro*, but have distinct functions within the cell. The dominant hydrogenase is Hyd1, which was constitutively expressed and active across growth phases, including after acute oxygen exposure and oxidative stress. Hyd1 was also significantly more abundant during active growth. This is consistent with its established role in fermentative metabolism and H_2_ production, and previous studies that show its production is stimulated by carbohydrates (5).

Most [FeFe]-hydrogenases are exquisitely sensitive to oxygen, which is thought to bind to the distal iron (Fe_d_) within the active site and ultimately resulting in degradation of the H-cluster (63–65). O_2_-tolerance has recently been characterised in two [FeFe]-hydrogenases, *Cb*A5H and *To*HydA. They adopt an O_2_-stable state via a conformational change that brings an active site cysteine within coordination distance of Fe_d_, and thus protects Fe_d_ from O_2_-binding. The conformational flexibility depends on residues distant from the active site surrounding a loop within the active site (13). Two of the *C. perfringens* hydrogenases, Hyd3 and Hyd4, were similar to the O_2_-tolerant group B hydrogenase, ToHydA (23). Hyd4 has an additional cysteine within its active site loop, further suggesting it may be capable of adopting an O_2_-stable state similar to ToHydA. Unexpectedly, the group A1 [FeFe]-hydrogenase Hyd1, which is structurally more similar to the O_2_-labile protein CpI was produced and active after oxygen exposure in our study, suggesting some degree of oxygen stability. This likely allows Hyd1 to retain its function after transient oxygen exposure and may passively contribute to the aerotolerance of *C. perfringens*. Comparing Hyd1 to *Cb*A5H, only one of the residues required to adopt an O_2_-stable state was present in the amino acid sequence and AlphaFold3 structural model (Leu296, equivalent to Leu364 in *Cb*A5H), suggesting this enzyme may rely on a different mechanism to tolerate oxygen (13, 23, 66, 67).

The two group B [FeFe]-hydrogenases were highly conserved and prevalent across the *C. perfringens* genomes examined. Despite this conservation, the physiological conditions under which these enzymes are expressed, and the specific functions they fulfil, remain elusive. Recent studies have shown that group B [FeFe]-hydrogenases are the dominant hydrogenases in the gut, and are central to hydrogen production in gut bacteria including *Bacteroides* spp. (21). The near-silent expression but highly conserved nature of these enzymes in *C. perfringens* suggests they may be important for supporting redox balancing under non-standard conditions. For example, these hydrogenases may support fermentation at low pH or *in vivo*, although these hypotheses remain to be tested. Additionally, HydM, a group B [FeFe]-hydrogenase from *Clostridiodes difficile* is represented in the core proteome of the spore, indicating that this enzyme may play a role in spore-associated metabolism either during production or germination of spores (16).

The most unique and interesting hydrogenase of the repertoire is Hyd2. Our findings further suggest that the hydrogenase-rubrerythrin fusion has a specialised role in peroxide detoxification, with the rubrerythrin domain being sufficient to support peroxide reduction, while the hydrogenase domain provides an additional contribution to competitive fitness. Previous work demonstrated that the purified *C. perfringens* enzyme can catalyse H_2_-dependent peroxide reduction *in vitro* (11), providing a potential mechanistic basis for this phenotype. We propose that the hydrogenase domain enables the enzyme to oxidise available H_2_, supplying electrons to the rubrerythrin domain for peroxide reduction. However, the ability of the rubrerythrin domain to reduce peroxide in the absence of the hydrogenase domain suggests that alternative cellular electron donors may also support this activity if H_2_ is unavailable. Given that Hyd1 generates substantial quantities of H_2_ during active growth, it is likely that this H_2_ is recycled by the hydrogenase-rubrerythrin fusion to support peroxide detoxification during transient oxygen exposure. Such a mechanism would provide a functional link between fermentative hydrogen production and oxidative stress defence, allowing *C. perfringens* to exploit an abundant metabolic by-product as an electron source for reactive oxygen species mitigation. Hyd2 abundance was also significantly increased during stationary phase, potentially reflecting an increased requirement for oxidative stress defence as cells transition from active growth, or to mitigate the production of non-respiratory endogenous reactive oxygen species (58, 67).

Although this study focused on a commensal strain, these findings may also have implications for understanding *C. perfringens* pathogenesis. During wound infection, *C. perfringens* may initially encounter oxidative stress associated with innate immune responses (68). Additionally, α-toxin can directly induce reactive oxygen species production in host cells and neutrophils (69, 70). Therefore, the ability to detoxify peroxide may provide an advantage during early neutrophil engagement, potentially before the onset of Perfringolysin O and α-toxin mediated leukostasis, and subsequent ischemia (68). Interestingly, *hyd2* expression was not induced by oxygen exposure and was actively decreased in acute oxidative stress conditions. Previous studies have shown that *C. perfringens* has several proteins important for mitigating oxidative stress including super oxide dismutase (SodA), and additional rubrerythrin-family proteins, which may be directed towards mitigation of acute peroxide exposure (71). Future studies will investigate this nuanced global response to oxidative stress. In conclusion, we have shown that *C. perfringens* uses a hybrid hydrogenase-rubrerythrin protein to actively mitigate the impacts of oxidative stress, revealing a direct link between hydrogen oxidation and stress tolerance, and highlighting the extensive modularity and functional diversity of [FeFe]-hydrogenases.

## Acknowledgements

We thank Dr. Milena Awad and Prof Paul King for helpful discussions. All proteomic analyses were conducted at the High-Precision Biomarker Discovery node of the Monash Proteomics and Metabolomics Platform, where infrastructure enabled by Bioplatforms Australia (BPA) and the National Collaborative Research Infrastructure Strategy (NCRIS) was utilised. Additional support was provided by Monash eResearch capabilities, including Research Data Storage and Nectar Research Cloud. We acknowledge the Protein Expertise Platform (PEP) at Umeå University for cloning of the hydrogenase genes for expression in *E. coli* and thank Dr. Uwe Sauer, and Dr. Mikael Lindberg for assistance. The PEP is a node of the Protein Production Sweden (PPS) national research infrastructure, funded by the Swedish Research Council. We acknowledge that this project was conducted on the traditional homelands of the Bunurong people, and recognize the Bunurong people as the sovereign First People of their Country.

## Notes

### Competing Interest Statement

The authors have declared no competing interest.

