## Supplemental Figures (S1 and S2) for "[FeFe]-hydrogenases prime oxidative stress tolerance in the anaerobic pathogen *Clostridium perfringens*"

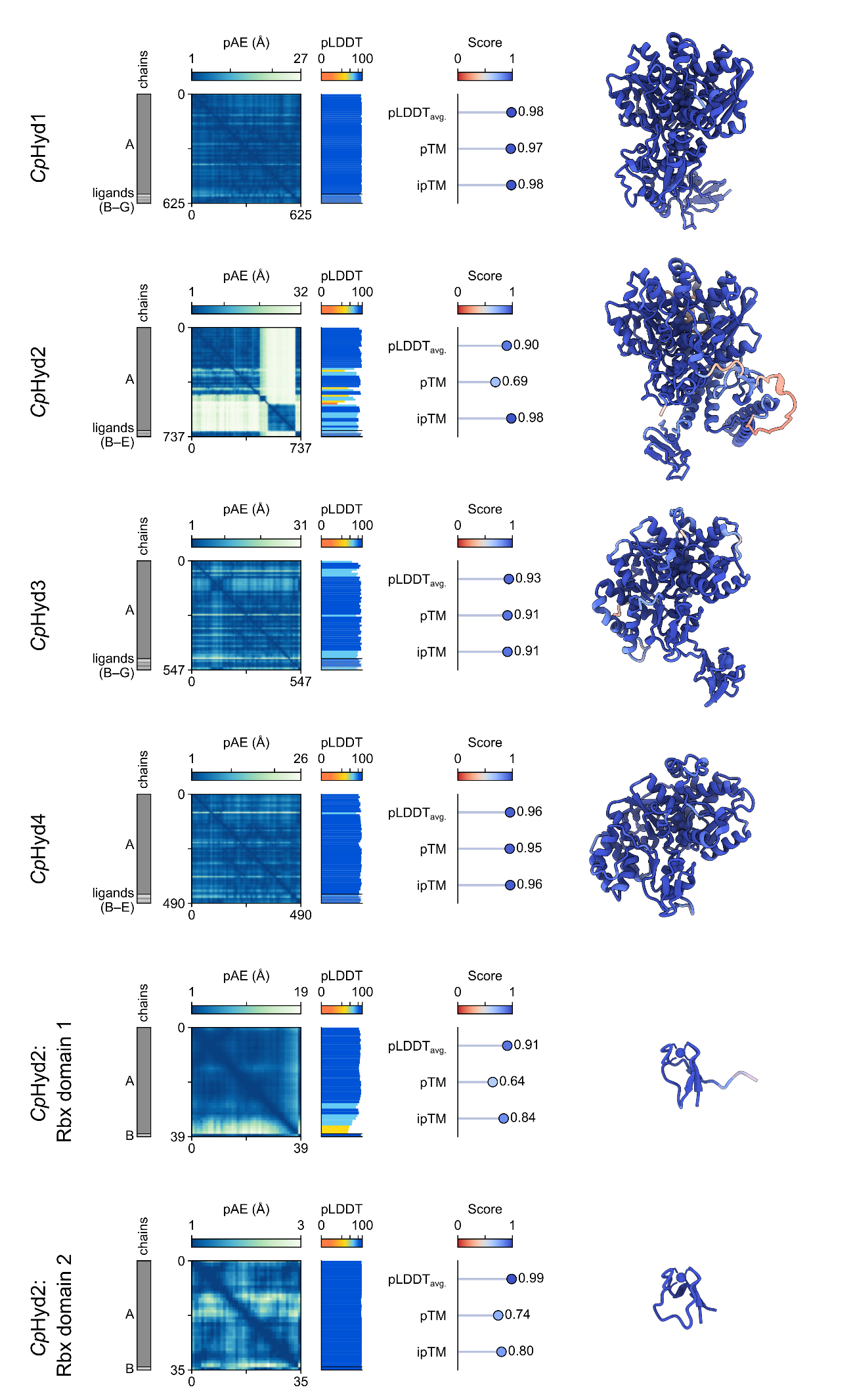

**Figure S1 AlphaFold-3 confidences scores for monomeric predictions.** Left panel: predicted aligned error (pAE) score matrix (y-axes; aligned residue; x-axes: scored residue). Right panel: structure coloured by predicted local distance difference test (pLDDT) score. Abbreviations: predicted template modelling score (pTM), interface predicted template modelling score (ipTM).

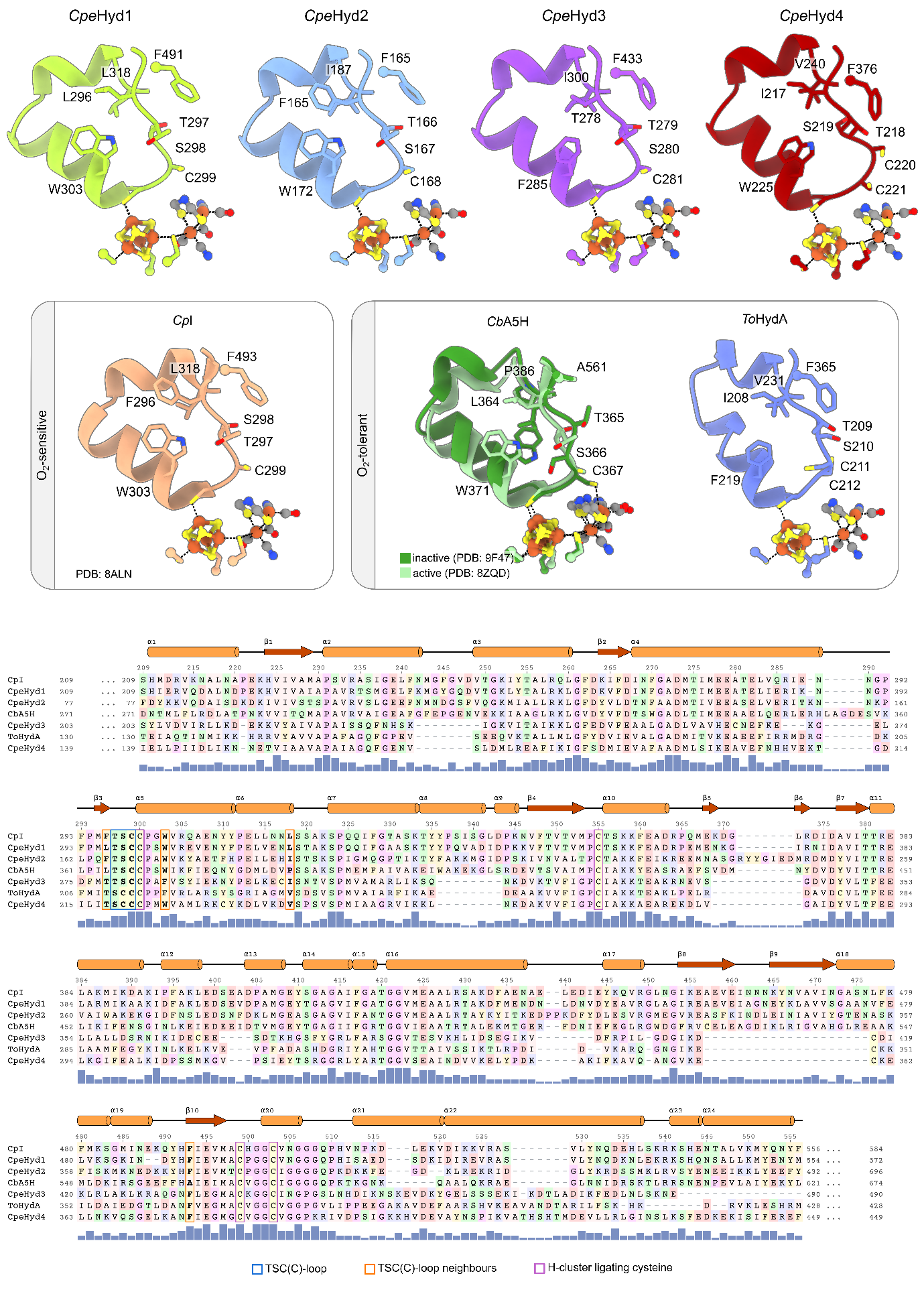

**Figure S2 TSC(C) loop structural and sequence comparison.** AlphaFold3 predicted structures and multiple sequence alignment of the TSC(C) loop, TSC(C) loop stabilizing residues and H-cluster ligating cysteines from O_2_-sensitive (CpI), O_2_-tolerant (Cb5AH, ToHydA)  and *C. perfringens* hydrogenases (CpHyd1-4).
